# Presynaptic Ca_V_2 channel abundance is regulated by the CAST/ELKS PDZ interaction domain

**DOI:** 10.64898/2026.12.04.771450

**Authors:** Bernard J Slater, Madhuri Bendale, Joe Zhou, Samuel M. Young

## Abstract

Active zone (AZ) proteins regulate presynaptic voltage-gated Ca^2+^ channel (Ca_V_) abundance which controls synaptic transmission. In the mammalian central nervous system (CNS), the CAST/ELKS protein family are core presynaptic AZ proteins which regulate presynaptic Ca_V_2 channel abundance. However, the mechanisms by which they regulate Ca_V_2 are not resolved. The CAST/ELKS proteins directly interact with the RIM proteins through a high affinity C-terminal PDZ-interaction domain. Although the CAST/ELKS RIM PDZ interaction has been proposed to be critical for targeting CAST/ELKS to the presynaptic AZ, whether this interaction regulates Ca_V_2 abundance is unknown. To test the role of this interaction, we expressed CAST/ELKS mutant proteins that deleted the PDZ interaction domain (ELKS ΔGIWA) or replaced the PDZ interaction domain with a plasma membrane targeting motif (ELKS ΔGIWA-GAP43) on the *Cast/Elks* null background at the calyx of Held presynaptic terminal. In addition, we expressed N-terminal deletion mutant (ELKS Δ161-200) which removes a domain that was proposed to control presynaptic AZ targeting. We found ELKS ΔGIWA or ELKS ΔGIWA-GAP43 failed to restore Ca^2+^ current levels to the levels with full-length ELKS while ELKS Δ161-200 did. Using confocal microscopy, we found that all the mutant proteins were targeted to the presynaptic terminal but both ELKS ΔGIWA and ELKS ΔGIWA-GAP43 were defective for AZ targeting. Based on these findings, we propose that CAST/ELKS PDZ interaction with the RIM-PDZ binding domain is a key regulator of presynaptic Ca_V_2 abundance and ELKS AZ localization.

**Abstract/Summary figure:** 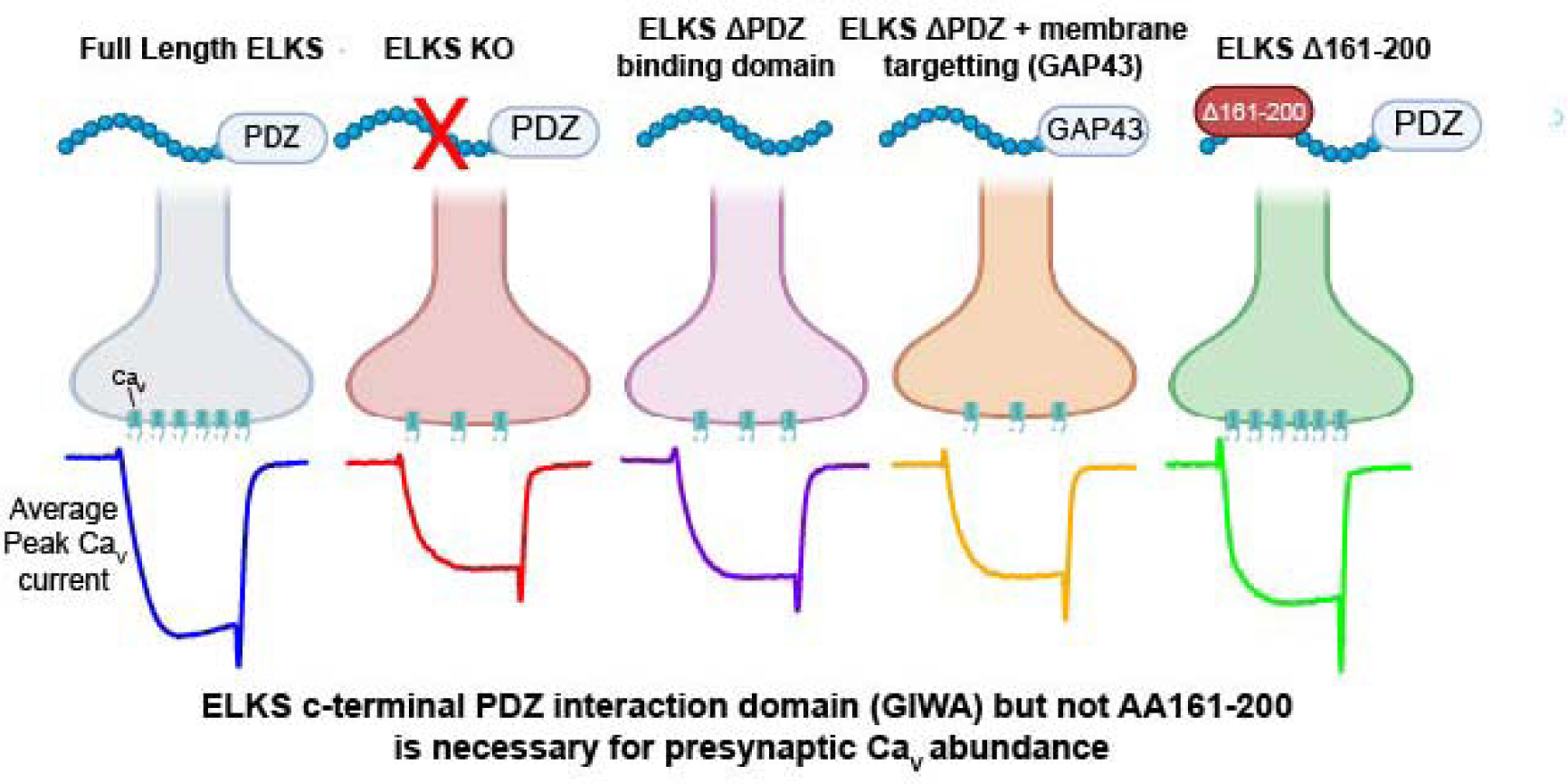

**Key Points Summary:**

- CAST/ELKS proteins are key active zone proteins that positively regulate presynaptic Ca_V_2 abundance but how they regulate Ca_V_2 channel abundance are unresolved.
- Loss of the CAST/ELKS PDZ interaction domain results in a reduction in presynaptic Ca_V_2 channel abundance and inability to localize Ca_V_2 channels to the presynaptic AZ
- Presynaptic targeting via a GAP43 trafficking sequence is insufficient to rescue presynaptic Ca_V_2 channel abundance or the ability to localize to the presynaptic AZ.
- Deletion of proposed N-terminal AZ targeting region (aa 161-200) does not impact presynaptic Ca_V_2 abundance
- CAST/ELKS PDZ interaction domain is essential for maintaining presynaptic Ca_V_2 channel abundance and targeting CAST/ELKS to the AZ.

## Introduction

Presynaptic voltage-gated calcium channel (Ca_V_) abundance and organization in the active zone (AZ) are key determinants that regulate synaptic transmission and neuronal circuit function (Young & Veeraraghavan, 2021). Since Ca_V_2 subtypes are the dominant Ca_V_ channel family regulating synaptic transmission in the mammalian CNS (Dolphin & Lee, 2020), elucidating the molecular mechanisms that control Ca_V_2 channel abundance are integral to understanding synaptic function. The AZ consists of a dense network of proteins that regulate Ca_V_ channel abundance and function (Dolphin & Lee, 2020). In the mammalian CNS, the CAST/ELKS protein family are core AZ components which are encoded by two genes, *Erc1* (CAST2/ELKS1/Rab6IP2A protein [ELKS]) and *Erc2* (CAST/ELKS2 protein [CAST]), (Ohtsuka *et al*., 2002; Wang *et al*., 2002; Deguchi-Tawarada *et al*., 2004), and are orthologs of *D. <u>melanogaster</u> Bruchpilot* (Wagh *et al*., 2006) and *C. elegans Elks* (Deken *et al*., 2005). The CAST/ELKS family are large, coiled-coil proteins that interact with other core active zone proteins: RIM (Ohtsuka *et al*., 2002), Munc13-1 (Wang *et al*., 2009), Bassoon, Piccolo (Takao-Rikitsu *et al*., 2004), Cavβ4 (Kiyonaka *et al*., 2012), and SAD-B Kinase (Mochida *et al*., 2016). Based on these interactions CAST/ELKS has been identified as a key regulator for synaptic function and neuronal circuit output.

Studies at *Drosophila* T-bar synapses originally identified that *Bruchpilot* the Drosophila homolog of CAST/ELKS is a critical regulator of Ca_V_2 abundance in the presynaptic terminal (Wagh *et al*., 2006). However, in *C. elegans* the CAST/ELKS homolog CeCAST is not an essential AZ protein. In mammals it was demonstrated that at conventional AZ synapses CAST/ELKS are key positive regulators of presynaptic Ca_V_2 abundance (Dong *et al*., 2018; Radulovic *et al*., 2020). Despite these conserved functions, protein conservation between the orthologs is 42% overall (Wagh *et al*., 2006; Hida & Ohtsuka, 2010), which suggests distinct molecular mechanisms that control presynaptic Ca_V_2 abundance across species. Unlike invertebrates, studies in mammals have demonstrated that CAST/ELKS directly interacts with RIM1/2 via the CAST/ELKS C-terminal PDZ binding motif (amino acids (aa) GIWA) and the RIM PDZ domain (Ohtsuka *et al*., 2002; Wang *et al*., 2002) and is a high affinity interaction (Lu *et al*., 2005). Furthermore, this interaction is critical for regulating exocytosis in superior cervical ganglion neurons and PC12 cells (Takao-Rikitsu *et al*., 2004; Inoue *et al*., 2006). Finally, CAST/ELKS directly interacts with Ca_V_β4 subunit of Ca_V_2 channels to modulate the voltage-dependence of activation (Kiyonaka *et al*., 2012). However, despite the importance of these interactions the specific molecular mechanisms by which CAST/ELKS regulates presynaptic Ca_V_2 abundance are not well understood.

To address these questions concerning the role of the ELKS PDZ-binding motif in regulating presynaptic Ca_V_2 abundance, we generated ELKS mutants which 1) deleted the PDZ binding epitope (ELKS ΔGIWA), 2) replaced the PDZ binding domain with the GAP43 membrane targeting domain (Liu *et al*., 1994; Hui *et al*., 2009) (ELKS ΔGIWA-GAP43), and 3) deleted a proposed N-terminal AZ targeting domain, aa 161-200, ELKS Δ161-200) region. We expressed these ELKS constructs using Helper Dependent Adenoviral (HdAd) viral vectors (Montesinos *et al*., 2016; Lubbert *et al*., 2017; Li *et al*., 2024) on a CAST/ELKS KO background (Dong *et al*., 2018; Radulovic *et al*., 2020) and performed whole cell patch clamp recordings on the calyx of Held presynaptic terminal at post-natal days (P) 9-11. The calyx of Held is a large glutamatergic presynaptic terminal in the auditory brainstem which contains all three Ca_V_2 subtypes at P9-11 (Kandler & Friauf, 1993; Forsythe, 1994; Forsythe *et al*., 1998; Wu *et al*., 1999; Holcomb *et al*., 2013; Young & Veeraraghavan, 2021). Using direct presynaptic Ca^2+^ current recordings, we found that expression of ELKS ΔGIWA or ELKS ΔGIWA-GAP43 resulted in a similar reduction of Ca^2+^ current levels as a CAST/ELKS KO terminal, while ELKS Δ161-200 restored Ca^2+^ current levels similar to FL ELKS calyces. Subsequently, using immunohistochemistry in conjunction with confocal microscopy we found that both ELKS ΔGIWA and ELKS ΔGIWA-GAP43 did not colocalize with the AZ marker protein Basson.

Based on our findings, we conclude that the binding of ELKS to RIM through the PDZ interaction domain is a key regulator of presynaptic Ca_V_2 abundance and AZ targeting. Therefore, we propose that the CAST/ELKS–RIM PDZ interaction functions as an important mechanism that regulates presynaptic Ca_V_2 channel abundance at the AZ.

## Material and Methods

### Ethical approval

University of North Carolina-Chapel Hill Animal Care Facility, approved under NIH assurance A3021-01 and certified by the State of North Carolina for use of living animals, and all experiments were done in accordance with the animal welfare laws of the University of North Carolina-Chapel Hill Institutional Animal Care and Use Committee and Office of Animals Resources and complied with accepted ethical best practice.

## Experimental design

### DNA constructs and recombinant viral vector production

#### DNA construct design and synthesis

Codon optimized (GENEart) ELKS Erc1 (Mus Musculus, Accesion No. NR_155458) was used to generate all chimeric ELKS constructs. All ELKS chimeric constructs were sequenced verified. All ELKS constructs contained an N-term ALFA tag (SRLEEELRRRLTE) (Gotzke *et al*., 2019) and HA (YPYDVPDYA) tag attached with linker sequences (GG and GGGS respectively). These constructs were individually cloned into the EcoRI and NotI sites of the 470 bp human synapsin (hSyn) neurospecific expression cassette (Montesinos *et al*., 2016; Dong *et al*., 2018) for use in HdAd viral constructs.

The following ELKS chimeric constructs were created:

Full length ELKS (FL ELKS), ELKS ΔGIWA: The ELKS C-term last four amino acid sequence GIWA was deleted ELKS ΔGIWA-GAP43: The ELKS C-term last four amino acid sequence GIWA was deleted and the GAP43 membrane targeting sequence (MLCCMRRTKQVEKNEDADIK) (Liu *et al*., 1994; Hui *et al*., 2009; Yao *et al*., 2012) was added to the C-term after the GIWA deletion. ELKS Δ161-200: The amino acids from 161 to 200 were deleted from N-term of ELKS (Inoue *et al*., 2006).

#### HdAd production

HdAd which co-expresses Cre recombinase and EGFP or mCherry under separate neurospecific expression cassettes driven by the 470bp hSyn promoter was produced as described previously (Montesinos *et al*., 2016; Dong *et al*., 2018). To produce chimeric ELKS HdAd, we followed standard protocols (Montesinos *et al*., 2016; Lubbert *et al*., 2017). Briefly, chimeric cDNA constructs driven by hSyn promoter expression cassette were cloned into the AscI site, pdelta23E4, which contains a separate expression of mCherry or EGFP markers (Palmer & Ng, 2005; Montesinos *et al*., 2011). The HdAd plasmid was linearized with PmeI and then transfected (Profection Mammalian Transfection System; Promega, Madison, WI, USA) into 116 producer cells. Helper virus (HV) was added the following day. Forty-eight hours post infection cells were subjected to three freeze/thaw cycles and lysate was collected. The HdAd vectors were amplified for total of five serial co-infections from 3 × 6cm tissue culture dishes followed by one 15cm dish and finally 30 × 15cm dishes of 116 cells (confluence ∼90%). HdAd was purified by CsCl ultracentrifugation. HdAd was stored at −80°C in storage buffer (10mM HEPES, 1mM MgCl_2_, 250mM sucrose, pH 7.4).

#### Determining the titer of purified HdAd

Purified helper-dependent adenoviral vectors (HdAds) were quantified by droplet digital polymerase chain reaction (ddPCR, (QX200 ddPCR System,Bio-Rad, Hercules, CA)), as described previously (Kul *et al*., 2024). Human Adenovirus 5 Reference Material (ARM) was purchased from ATCC (VR-1516). For ddPCR-based titer determination, 0.5 x 10^6^ HeLa cells were seeded in six-well plates and infected with the HdAd preparations, or ARM. After 4 hours of infection, the cells were lysed using an NP-40 solution. Nuclear DNA was then purified (DNeasy Blood & Tissue Kit, QIAGEN) and analyzed by ddPCR to determine the viral titers. The titers in transfection units (TU), of the purified HdAd preparations carrying the indicated constructs were as follows: Cre-EGFP: 8.15 x 10¹ TU/mL, FL ELKS: 1.50 x 10¹¹TU/mL, ELKS ΔGIWA: 2.18 x 10¹¹TU/mL, ELKS ΔGIWA-GAP43: 1.27 x 10¹¹TU/mL, and ELKS Δ161-200: 1.85 x 10¹¹TU/mL.

#### Validation of HdAd chimeric protein expression

HEK293 cells were plated in 6cm culture dishes and infected with HdAd vectors containing each of the chimeric ELKS proteins at 2000vp/cell. Following 48 hours to allow for expression of the chimeric proteins, cells were harvested cells were collected and lysed in RIPA buffer containing: 10mM Tris-Cl pH 8.0, 1mM EDTA, 1% Triton-X 100, 150mM NaCl, protease inhibitor (11836153001; Roche, Basel, Switzerland), and 20µg of protein was run via SDS-PAGE and transferred using Trans-Blot Turbo (1704157; Bio-Rad).

Membranes were then blocked overnight at 4°C in 5% nonfat dry milk in tris buffered saline with 0.25% tween-20 (TBS-T). Membranes were then incubated for 1hr at room temperature (RT) with primary antibodies to ALFA and β-actin (1:1000 mouse anti-ALFA, 1582; Nanotag Biotechnologies, and 1:5000 mouse anti-β-actin, A2228; Sigma-Aldrich). Membranes were serially washed in TBS-T, then incubated with secondary antibody for 1hr RT (goat anti-mouse IgG-HRP 1:5000, 32230; ThermoFisher Scientific). Following serial wash steps, membranes were then reacted with enhanced chemiluminescence substrate (1705062; Bio-Rad), and chemiluminescent signals were captured using an Amersham Imager 600.

#### Stereotactic injection

Stereotactic injection of HdAds into the cochlear nucleus (CN) was performed at P1, using stereotaxic procedures as previously described (Radulovic *et al*., 2020). Briefly, CAST(KO)/ELKS(cKO) mice (Dong *et al*., 2018; Radulovic *et al*., 2020) were anesthetized via hypothermia for 5 minutes in an ice bath, depth of anesthesia was confirmed by absence of pinch response. After the animals were anesthetized, a glass needle with tip opening ∼20μm filled with viral vector was used to inject into the cochlear nucleus. A total of approximately 2μL HdAd solution was injected at a flow rate of 1μL/min. Afterwards, the glass needle was left in place for 1 minute to dissipate potential back pressure and then slowly removed. Animals were then placed on a 37°C heating pad, and upon full recovery were returned to their cage with the dam.

#### Preparation of acute slices

Acute brain slices were prepared as described previously (Chen *et al*., 2013). Briefly, after decapitation of P9-11 mice of either sex, the brains were extracted and immersed in ice-cold low Ca^2+^ artificial cerebrospinal fluid (aCSF) containing (in mM): 125 NaCl, 2.5 KCl, 3 MgCl_2_, 0.1 CaCl_2_, 10 glucose, 25 NaHCO_3_, 1.25 Na_2_HPO_4_, 0.4 L-ascorbic acid, 3 myo-inositol, and 2 Na-pyruvate, pH 7.3–7.4 (310mOsm/L). aCSF solution was continuously bubbled with 95% O_2_ and 5% CO_2_. Acute brain slices (200μm thickness) containing the medial nucleus of the trapezoid (MNTB) body were obtained using a vibratome (VT1200S, Leica, Biosystems, Nussloch, Germany). Slices were immediately transferred to standard aCSF (37°C, continuously bubbled with 95% O_2_/5% CO_2_) which differed from the slicing buffer in that it contained 2mM MgCl_2_ and 1mM CaCl_2_. After 1h of incubation for recovery, slices were transferred to a recording chamber with the same aCSF at room temperature (25°C).

#### Acute slice electrophysiology

In all experiments, slices were continuously perfused with oxygenated aCSF and visualized using an upright microscope (BX51W; Olympus, Tokyo, Japan) through 4x air or 60x water-immersion objectives (LUMPlanFL N; Olympus) and a camera (Luca^EM^ S; Andor). Patch clamp recordings were performed using an EPC 10/2 patch clamp amplifier, operating with PatchMaster version 2×97(HEKA, Lambrecht, Germany). Data were low pass filtered at 6 kHz and sampled at a rate of 50 kHz. Calyces transduced with HdAd were identified visually with co-expressed mEGFP (Cre) and mCherry (ELKS) markers. A Polychrome V xenon bulb monochromator (TILL Photonics, Grafelfing, Germany) was used to visualize mEGFP and mCherry with 470 or 560 nm light, respectively.

#### Presynaptic Ca^2+^ current recordings

To isolate presynaptic Ca^2+^ currents, aCSF was supplemented with 1 or 1.5μM tetrodotoxin (TTX; Alomone), 100μM 4-aminopyridin (Tocris, Bristol, UK), and 20mM tetraethylammonium chloride (TEA; Sigma-Aldrich) to block Na^+^ and K^+^ channels. Calyces were whole-cell voltage clamped at −80mV. Current–voltage (I–V) relationships were recorded in the presence of 1mM CaCl_2_ and 2mM MgCl_2_. Presynaptic patch pipette with open tip diameters of 4.5–6.5MΩ resistance were pulled from 1.5mm thin-walled borosilicate glass (Sutter Instruments) and were filled with the following internal solution (in mM): 145 Cs-gluconate, 20 TEA-Cl, 10 HEPES, 2 Na_2_-phosphocreatine, 4 MgATP, 0.3 NaGTP, and 0.5 EGTA (pH 7.4, 325–340 mOsm). Pipettes were coated with dental wax to minimize stray capacitance and improve voltage clamp quality. Presynaptic series resistance was less than 18MΩ and was compensated online to below 6MΩ (typically 3MΩ) for I–V recordings. Leak and capacitive currents were subtracted online. Cells with series resistance >18 MΩ and leak currents >150pA were excluded from the analysis.

#### Analysis of electrophysiological data

All data were analyzed using NeuroMatic (Rothman & Silver, 2018) in Igor Pro, version 8.0 (Wavemetrics, Portland, OR, USA). Voltage dependence of channel activation was described by both peak and tail currents as functions of voltage. Peak currents were fitted according to a Hodgkin–Huxley formalism with four independent gates assuming a Goldman–Hodgkin–Katz open-channel conductance :

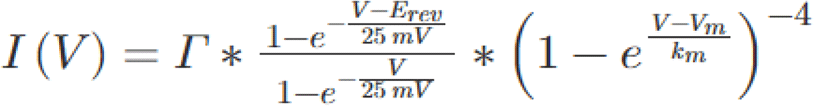

with *E*_rev_ as reversal potential, *V*m as half-maximal activation voltage per gate and *k*m as the voltage dependence of activation. Tail currents were measured as peaks minus baseline and fitted with a Boltzmann function:

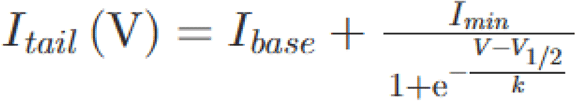

where *V*_1/2_ represents the half-maximal voltage and k the corresponding slope factor.

#### Histology

After terminal anesthesia, P10-13 mice were transcardially perfused with ice cold PBS followed by 4% PFA-PBS. After 24 h brains were placed into 30% sucrose-PBS until they sunk. Brains were then sectioned at 50µm on a vibrating tissue slicer and transferred to PBS. Sections were incubated overnight at 4°C in blocking solution (1% normal goat serum, 0.3% Triton X-100, in PBS pH 7.4) and then overnight at 4°C with primary antibodies (Mouse anti Bassoon 1:1000, ADI-VAM-PS003 50µg/100µL, Enzo Life Sciences, Farmingdale, NY, Fluotag-X2 anti-ALFA 1:250 10nM, N1502-Ab635P-L, NanoTag Biotechnologies, Gottingen, Germany) diluted in blocking buffer. Sections were washed PBS with 0.3% triton-X 100 (PBST) and then incubated overnight at 4°C with a fluorescent secondary antibody (Alexa Fluor Plus 405 goat anti-mouse 1:250, A48255, Invitrogen, Waltham, MA) diluted in blocking solution. Coverslips were mounted on slides with FluoroMount G (ThermoFisher, Waltham, MA).

#### Imaging and Image analysis

Confocal laser-scanning micrographs of MNTB neurons and calyces of Held were acquired with a Leica Stellaris 8 confocal microscope equipped with a tunable white light laser and hybrid detectors. Images were taken using a 100x objective, with a further 2.85x digital zoom. Due to variability in the staining and microscope hardware, laser power and gain were optimized to ensure that all signals collected were in the linear range of detection. ROIs were drawn around each calyx using the mCherry fill to identify transduced calyces. Overlap analysis was performed on these ROIs with the BIOP JACoP (Bolte & Cordelières, 2006), using OTSU thresholding on the Bassoon and ALFA channels to yield the Mander’s overlap coefficients (Pastorek *et al*., 2016), We used M_2_ in our analysis which is ratio of the overlap of ALFA-ELKS pixels and Bassoon pixels to the total amount of ALFA-ELKS pixels within the defined ROI. Identical parameters were applied in JACoP to analyze each genotype.

Localization overlap of the ELKS/Bassoon signal intensity was calculated in ImageJ using a 2µm length line averaged over a 0.05µm width for 2 delineated AZ per calyx using two nearby Bassoon puncta. The covariance of the signal intensity of these two signals were then assessed using the polyfit function in Matlab to assess the linear fit. For each of these fits, the goodness of fit, r-squared was taken and compared across genotypes. Fluorescence distribution for each genotype was calculated using a similar line in ImageJ starting at the internal face of the calyx localized using the mCherry fill and passing through a Bassoon punctum. Values were averaged across all measured calyces and plotted with standard deviation.

#### Statistical analysis

All statistical tests were conducted in Prism, version 10.6 (GraphPad Software Inc., San Diego, CA, USA). Nine to eleven electrophysiological recordings were acquired in each experimental condition from 8 to 10 brain slices of 6 to 10 mice. All data were tested for normal distribution by performing a Shapiro–Wilk test for normality and variances of all data were estimated and compared using Bartlett’s test. Electrophysiological data were compared with one-way analysis of variance (ANOVA) with a post hoc Dunnett’s test. Imaging data were compared using a one-way ANOVA and a Kruskal-Wallis post hoc test as the data were non-normally distributed. The ELKS full length dataset was used as the control, normal Ca_V_2 abundance and function, group after Figure 1. Data are reported as the mean ± SD. *p*<0.05 was considered statistically significant.

**Figure 1.**
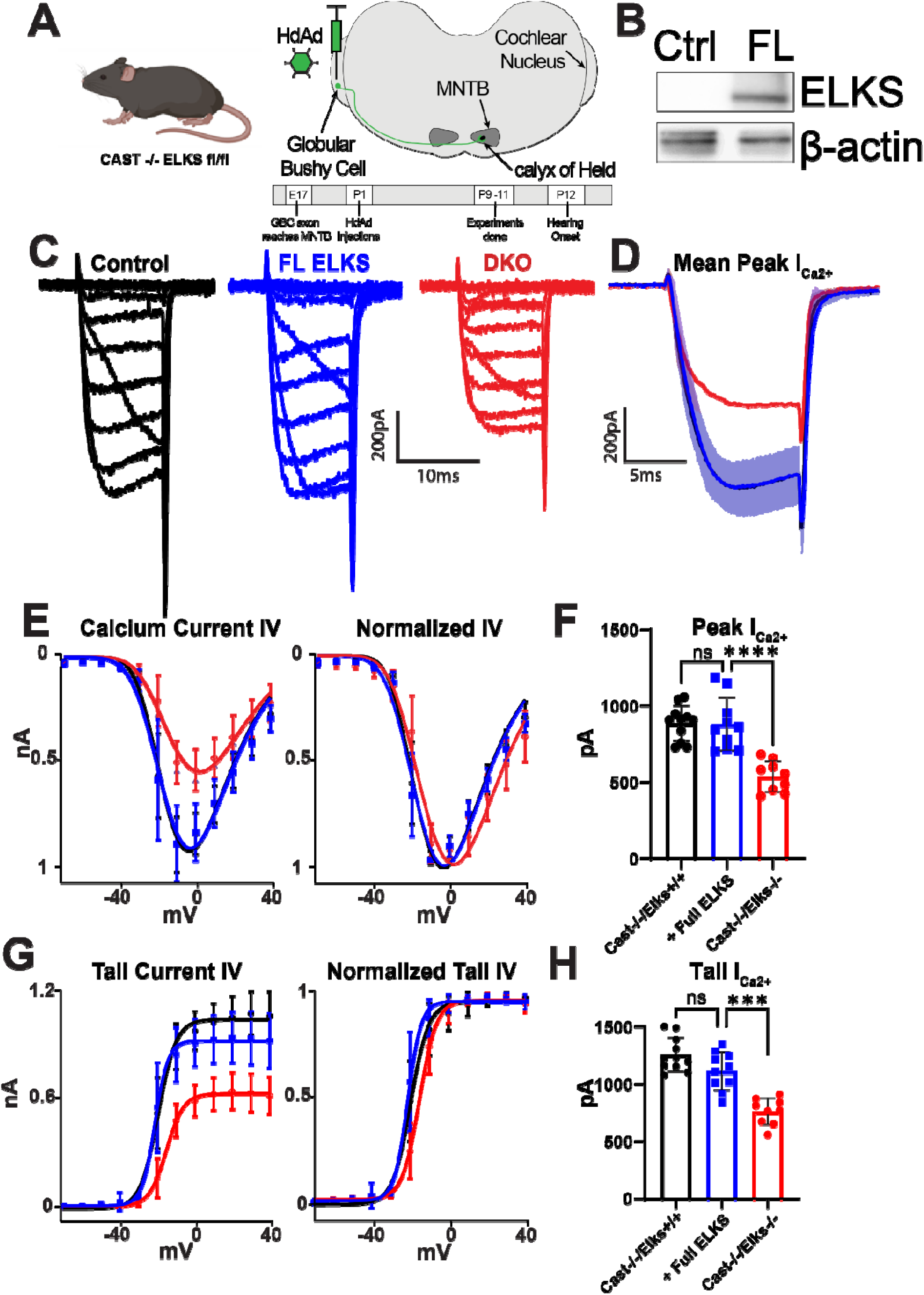
Expression of full-length ELKS in Cast/Elks^-/-^ mouse rescues I_Ca_ at the calyx of Held. A. CAST KO and floxed ELKS mouse model and experimental design and timeline; HdAd injections of Cre with and without chimeric ELKS proteins in calyx of Held at P1 with subsequent presynaptic recordings at p9-11 B. Western blot showing ALFA antibody reactivity to chimeric ELKS protein generated by HdAd compared to uninfected control cells. C. Sample traces of 10ms voltage steps from -70mV to +40mV from control (black), full length ELKS (blue), and the DKO condition (red). D. Average peak I_Ca_ traces across all cells from control (black, n=11), full length ELKS (blue, n=10), and the DKO condition (red, n=9). E. Current/Voltage (IV) relationship of Ca^2+^ currents, left, and normalized currents to the maximal Ca^2+^ current (I/I_Max_), right. F. Comparison of peak Ca^2+^ current as measured from start of the depolarization step to before the tail current; one way ANOVA, Tukey’s post hoc. G. IV relationship of tail currents as in D, left, and normalized to the maximal tail current (I_tail_/I_tail-MAX_). H. Comparison of tail Ca^2+^ current; one way ANOVA, Tukey’s post hoc.

## Results

### Expression of full-length ELKS rescues presynaptic Ca_V_2 currents

Loss of CAST/ELKS results in a severe reduction in presynaptic Ca_V_2 abundance at the calyx of Held prior to the onset of hearing (P9-11) when the calyx is a mixed Ca_V_2 subtype terminal. Therefore, we used the P9-11 calyx of Held to gain mechanistic insight into how CAST/ELKS regulates presynaptic Ca_V_2 channel abundance. To do so we created an HdAd vector that expressed full-length ELKS (See materials and Methods) using our neurospecific low level transgene expression cassette (Figure 1A, left). Subsequently, to determine the ability of full-lengths ELKS to rescue presynaptic Ca_V_2 abundance, we injected HdAd Cre or co-injected HdAd Cre with HdAd Elks into the cochlear nucleus (CN) at P1 in the CAST(KO)/ELKS(cKO) mice (Figure 1A, right) (Radulovic *et al*., 2020; Li *et al*., 2024). We then performed direct whole-cell patch clamp recordings at the P9-11 calyx of Held of either wild-type (uninjected), *Cast/Elks* null (DKO), or full lengths ELKS (FL ELKS, Figure 1B) rescue and carried out current to voltage (I-V) analysis (Figure 1C-E, Table 1).

**Table 1.** ELKS Full length rescue measurements of currents, voltage dependances, and capacitances.

| Parameter | Mean | SD | n | p | test |
|---|---|---|---|---|---|
| Peak Ca currents ELKS KO (pA) |  |  |  |  |  |
| CAST-/- ELKS +/+ (Naïve) | 886.84 | 114.04 | 11 | control | One-way ANOVA |
| CAST/ELKS -/- | 539.99 | 101.07 | 9 | <0.0001 | Tukey’s post-hoc |
| Full-length ELKS | 881.09 | 172.83 | 10 | 0.9 |  |
| Peak Ca Tail currents ELKS KO (pA) |  |  |  |  |  |
| CAST-/- ELKS +/+ (Naïve) | 1270.86 | 151.91 | 11 | control | One-way ANOVA |
| CAST/ELKS -/- | 763.19 | 114.26 | 9 | <0.0001 | Tukey’s post-hoc |
| Full-length ELKS | 1116.41 | 165.31 | 10 |  |  |
| ICa km ELKS KO (mV) |  |  |  |  |  |
| CAST-/- ELKS +/+ (Naïve) | 13.62 | 3.23 | 11 | Control | One-way ANOVA |
| CAST/ELKS -/- | 21.92 | 11.67 | 9 | 0.034 | Tukey’s post-hoc |
| Full-length ELKS | 14.36 | 3.43 | 10 | 0.97 |  |
| Tail Vhalf ELKS KO (mV) |  |  |  |  |  |
| CAST-/- ELKS +/+ (Naïve) | 19.05 | 3.79 | 11 | Control | One-way ANOVA |
| CAST/ELKS -/- | 15.00 | 3.15 | 9 | 0.043 | Tukey’s post-hoc |
| Full-length ELKS | 20.66 | 3.56 | 10 | 0.56 |  |
| Membrane Capacitance ELKS KO (pF) |  |  |  |  |  |
| CAST-/- ELKS +/+ (Naïve) | 17.40 | 4.71 | 11 | Control | One-way ANOVA |
| CAST/ELKS -/- | 15.44 | 2.95 | 9 | 0.048 | Tukey’s post-hoc |
| Full-length ELKS | 21.91 | 7.91 | 10 | 0.72 |  |

We found no difference in steady state peak calcium current (I_Ca_) amplitude between full-length ELKS rescue and wild-type (881.09 ± 172.83pA FL n=10 vs 886.84 ± 114.05pA wild-type p=0.99, Figure 1F). In addition, similar to previously published data (Radulovic *et al*., 2020) loss of CAST/ELKS resulted in a ∼40% reduction of the peak I_Ca2+_ (886.84 ± 114.05pA, wt n=11 vs 539.99 ± 53.99pA, KO n=9, p<0.0001 Figure 1F). Analysis of the tail currents (Figure 1G,H) showed a maximum current in the FL ELKS rescue similar to wild-type (1116.41 ± 165.31pA, FL, 1270.86 ± 151.91pA, p=0.078) and significantly larger than the DKO condition (763.79 ± 114.26pA p<0.0001). Finally, analysis of the voltage dependent kinetics of activation revealed no difference between FL ELKS and wild-type. Based on these results, we demonstrate that expression of full-length ELKS rescues presynaptic Ca_V_2 abundance and function that is indistinguishable from wild-type calyces. Therefore, for all experiments going forward we used full-length ELKS rescue as our control.

### Loss of the ELKS–RIM interaction reduces presynaptic Ca_V_2 currents

CAST/ELKS and RIM1/2 regulate presynaptic Ca_V_2 channel abundance (Dong *et al*., 2018). The ELKS–RIM PDZ interaction domain with RIM PDZ binding domain has an extremely high affinity interaction (Kd ∼270nM), which has been proposed as a central AZ organizer (Lu *et al*., 2005). Therefore, to test if this direct interaction is essential for regulating presynaptic Ca_V_2 abundance, we generated an HdAd that expressed a C-terminally truncated ELKS construct lacking the four C-terminal amino acids: Gly-Ile-Trp-Ala (ELKS ΔGIWA, Figure 2A). These four C-terminal amino acids are responsible for the direct interaction between CAST/ELKS and the RIM PDZ domain. We performed Westen Blot analysis of HEK293 cells infected with our HdAd ELKS ΔGIWA and found that this construct was successfully expressed (Figure 2A). Subsequently, we injected HdAd ELKS ΔGIWA with our HdAd Cre virus as previously described.

**Figure 2.**
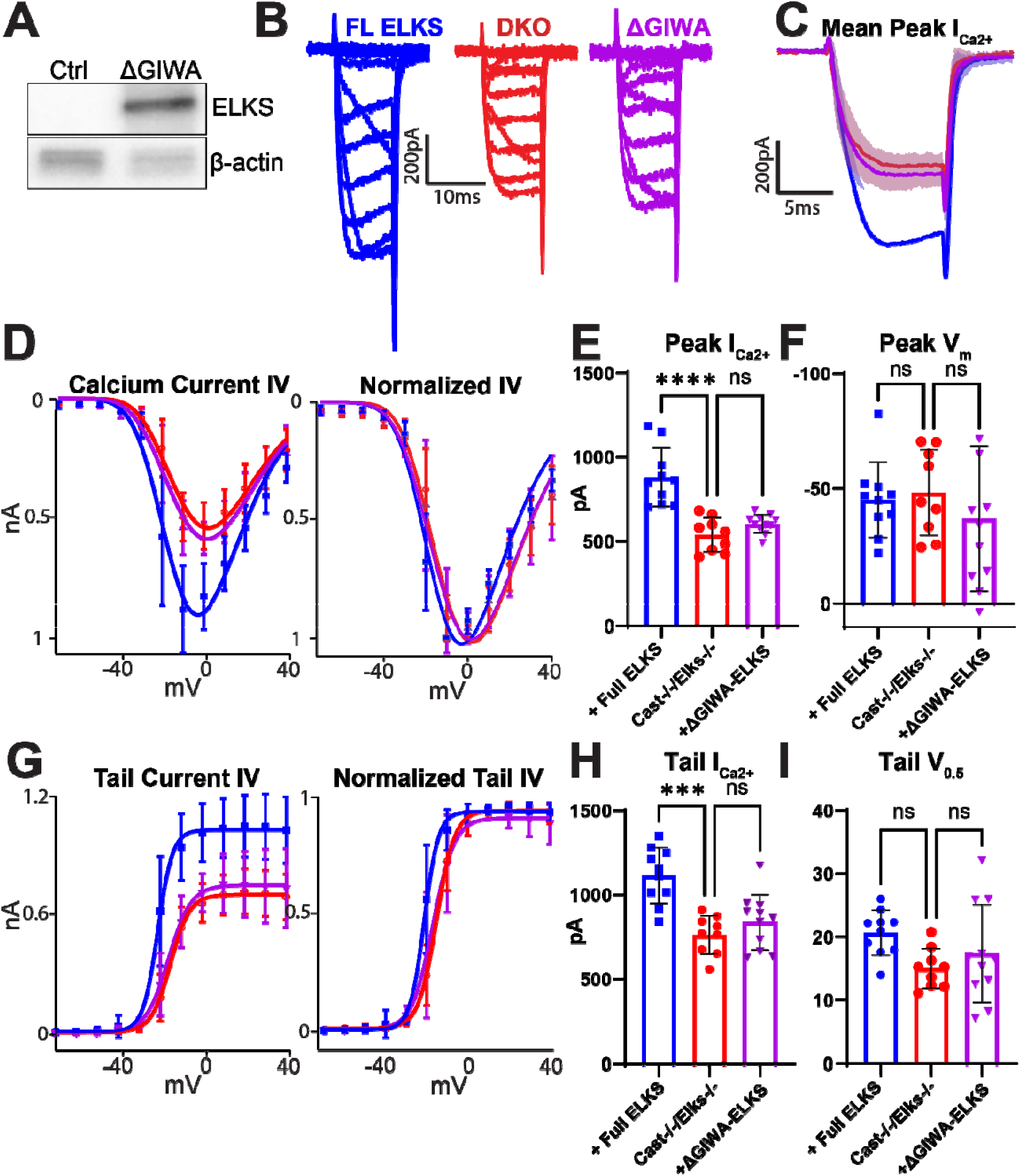
Deletion of the ELKS PDZ binding domain shows I_Ca_ similar to complete ablation of CAST/ELKS. A. Western blot showing ALFA antibody reactivity to chimeric ΔGIWA ELKS protein generated by HdAd with uninfected control HEK297 cells. B. Representative series of whole-cell voltage-clamp I_Ca_ traces elicited by depolarizing steps from -70 to+40mV for FL ELKS (blue, n=10), DKO (red, n=9), and ΔGIWA ELKS (purple n=11) calyces. C. Average peak I_Ca_. D. IV relationship of Ca^2+^ currents in B, left, and normalized currents to the maximal Ca^2+^ current (I/I_Max_), right. E. Comparison of peak Ca^2+^ current as measured from start of the depolarization step to before the tail current; one way ANOVA, Tukey’s post hoc. F. Half-maximal activation voltage per gate (V_m_) across conditions; one way ANOVA, Tukey’s post hoc. G. IV relationship of tail currents, left, and normalized to the maximal tail current (I_tail_/I_tail-MAX_), right. H. Comparison of tail Ca^2+^ current; one way ANOVA, Tukey’s post hoc. I Half-maximal tail activation from Boltzmann fit; one way ANOVA, Tukey’s post hoc.

Direct presynaptic Ca^2+^ recordings at calyces that expressed ELKS ΔGIWA revealed a significant reduction total I_Ca_ and tail currents compared to rescue with FL ELKS (Figure 2B/C), total I_Ca_ (605.08 ± 53.99pA ELKS ΔGIWA n=10, vs 881.09 ± 172.83pA FL n=10, p<0.0001) and tail current magnitude (804.71 ± 126.71pA ELKS ΔGIWA vs 1116.41 ± 165.31pA FL p=0.0035). We found no difference between the tail currents of ELKS ΔGIWA and the DKO condition (804.71 ± 126.71pA ELKS ΔGIWA vs 763.19 ± 114.26pA p=0.76, Figure 2G/H)). We next evaluated whether the loss of the ELKS-RIM interaction altered the voltage-dependent activation kinetics (Figure 2D/G). Our analysis revealed no differences in V_m_ (Figure 2F) or the V_0.5_ (Figure 2I) between ELKS ΔGIWA and FL ELKS (Table 2). These data demonstrate that while ELKS-RIM PDZ interaction is critical for targeting Ca_V_2 channels to the presynaptic membrane, the ELKS-RIM PDZ interaction is not a key regulator of Ca_V_2 voltage dependence of activation.

**Table 2.** ELKS ΔGIWA and ELKS ΔGIWA GAP43 measurements of currents, voltage dependances, and capacitances.

| Parameter | Mean | SD | n | p | test |
|---|---|---|---|---|---|
| Peak Currents (pA) |  |  |  |  |  |
| Full-length ELKS | 881.1 | 172.8 | 10 | Control | One-way ANOVA |
| ELKS ΔGIWA | 605.1 | 53.99 | 11 | 0.0001 | Tukey’s post-hoc |
| ELKS ΔGIWA GAP43 | 565.3 | 139.16 | 10 | 0.0001 |  |
| CAST/ELKS -/- | 540.0 | 101.1 | 9 | 0.0001 |  |
| ICa km ELKS KO (mV) |  |  |  |  |  |
| Full-length ELKS | 14.36 | 3.43 | 10 | Control |  |
| ELKS ΔGIWA | 14.36 | 4.99 | 11 |  |  |
| ELKS ΔGIWA GAP43 | 15.25 | 6.20 | 10 |  |  |
| CAST/ELKS -/- | 21.92 | 11.67 | 9 |  |  |
| Tail Vhalf ELKS KO (mV) |  |  |  |  |  |
| Full-length ELKS | 20.66 | 3.56 | 10 | Control |  |
| ELKS ΔGIWA | 17.37 | 7.75 | 11 |  |  |
| ELKS ΔGIWA GAP43 | 13.45 | 4.94 | 10 |  |  |
| CAST/ELKS -/- | 15.00 | 3.15 | 9 |  |  |
| Membrane Capacitance (pF) |  |  |  |  |  |
| Full-length ELKS | 21.91 | 7.91 | 10 | Control | One-way ANOVA |
| ELKS ΔGIWA | 23.15 | 6.4 | 11 | 0.96 | Tukey’s post-hoc |
| ELKS ΔGIWA GAP43 | 14.13 | 5.15 | 10 | 0.029 |  |
| CAST/ELKS -/- | 15.44 | 2.95 | 9 | 0.10 |  |

### The ELKS PDZ binding motif is critical for presynaptic AZ localization

Although we discovered that the ELKS PDZ binding domain was a key regulator of presynaptic Ca_V_2 abundance, the ELKS-RIM PDZ interaction is postulated to be critical for targeting ELKS to the presynaptic AZ. Therefore, to determine if the inability to rescue Ca_V_2 abundance was due to CAST/ELKS not being targeted to the AZ, we carried out immunohistochemistry (IHC) and confocal microscopy to evaluate the localization of ELKS and ELKS ΔGIWA relative to bassoon, a core presynaptic AZ protein. Calyces that were transduced by our HdAd vectors were identified using mCherry and the ALFA antibody was used to localize ELKS as our ELKS constructs contained the ALFA epitope tag.

We found significant ALFA immunoreactivity that was specifically found in the MNTB contralateral to the injected CN. However, we found no detectable signal in the ipsilateral MNTB that was not transduced (Figure 3A), indicating that ALFA immunoreactivity is not a result of background signal. Subsequently, confocal imaging of the transduced calyces revealed distinct localization differences between FL ELKS and ELKS ΔGIWA. We found that FL ELKS exhibited a sharp, punctate localization in presynaptic terminal that was similar to Bassoon, while ELKS ΔGIWA exhibited a diffuse signal throughout the calyx (Figure 3B). To quantitatively assess how the loss of the ELK PDZ binding motif impacted ELKS localization to the AZ we calculated the Manders overlap coefficient (M_2_) using OTSU thresholding on ROIs drawn around each transduced calyx. The covariance of fluorescence signal was measured using linear regression of the normalized intensity profiles. We found that ELKS ΔGIWA has a significant reduction in overlap with Bassoon in comparison to FL ELKS (0.36 ± 0.074 FL n=48 calyces from 3 mice vs 0.32 ± 0.049 ELKS ΔGIWA n=53 calyces from 3 mice, p=0.0097, Figure 3D). In addition, we observed a significant reduction in covariance for the ELKS ΔGIWA group compared to FL ELKS, as evidenced by a decreased goodness-of-fit coefficient (R^2^ 0.47 ± 0.19 FL ELKS vs 0.26 ± 0.21 ELKS ΔGIWA p<0.0001, Figure 3E). Based on these findings, we conclude that the ELKS–RIM PDZ interaction is required for localization of ELKS to presynaptic membrane and the AZ.

**Figure 3.**
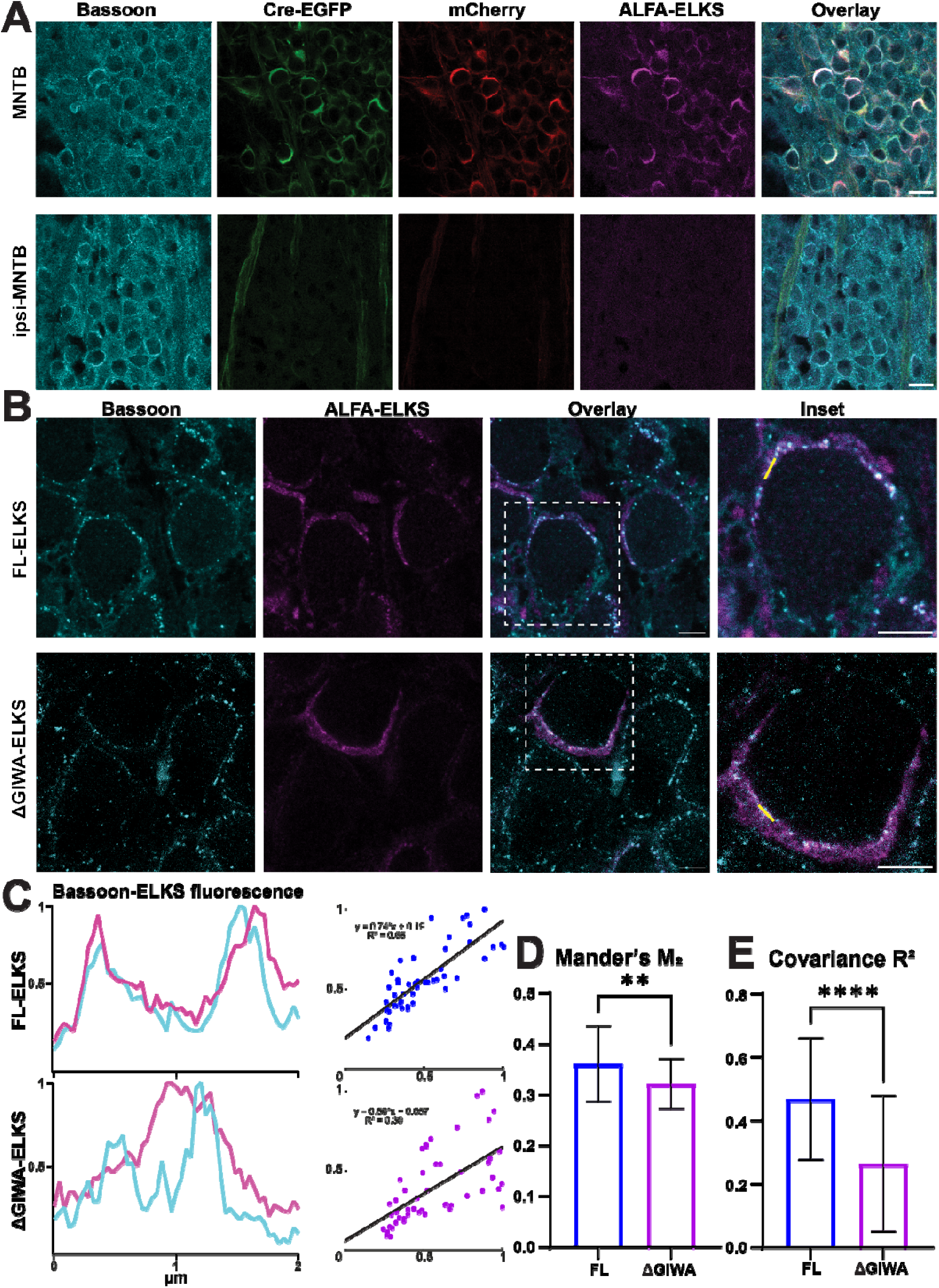
Deletion of the PDZ binding domain results in loss ELKS localization to presynaptic AZ. A. Low-magnification confocal micrographs of the MNTB contralateral (transduced) and ipsilateral (non-transduced) to the cochlear nucleus injection, immunolabeled for Bassoon (cyan), Cre-EGFP (green), mCherry cytoplasmic fill (red), and ALFA-ELKS (magenta). Scale bars, 20µm. B. High-magnification confocal images of transduced calyces expressing either FL ELKS or ELKS ΔGIWA. Scale bars, 5µm. Right, inset box with 2µm “line scan” drawn across 2 Bassoon-labeled AZs. C. Left. Example peak-normalized fluorescence intensity profiles for Bassoon (cyan) and ALFA-ELKS (magenta) along the 2µm line scans for FL ELKS (top) and ELKS ΔGIWA (bottom). Right. Linear regression scatter plots of (left) normalized Bassoon versus ALFA-ELKS fluorescence intensity across scanned active zones. D. Summary bar graphs of the Manders overlap coefficient between FL ELKS (n=48 calyces, 3 mice) and ELKS ΔGIWA (n=50 calyces, 3 mice). E. Spatial covariance as described by the goodness of fit (R^2^) of the linear regressions of FL ELKS and ELKS ΔGIWA.

### Targeting ELKS to the presynaptic membrane does not rescue Cav2 abundance

Since the ELKS-RIM PDZ interaction is critical for targeting ELKS to the AZ, we wanted to determine if the inability to target ELKS to the AZ was responsible for the reduction in Ca_V_2 abundance. The N-terminal 20 amino acid GAP43 (MLCCMRRTKQVEKNEDADIK) is sufficient to target proteins to the presynaptic membrane (Liu *et al*., 1994; Hui *et al*., 2009; Yao *et al*., 2012). Therefore, we created an ELKS ΔGIWA-GAP43 chimera in which the C-terminal GIWA sequence required for direct binding to the RIM PDZ domain was replaced with the GAP43 membrane targeting sequence. We created an HdAd ELKS ΔGIWA-GAP43 and using Western Blot confirmed expression of the chimera (Figure 4A). Subsequently we expressed ELKS ΔGIWA-GAP43 and performed IV analysis as previously described. IV analysis on presynaptic Ca^2+^ current revealed that ELKS ΔGIWA-GAP43 calyces had significant reductions in peak I_Ca_ magnitude (Figure 4B) compared FL ELKS (565.33 ± 139.16pA for ΔGIWA-GAP43 n=10 vs. 881.09 ± 172.83pA FL ELKS n=10 p<0.0001, Figure 4C/E) and were similar to ELKS ΔGIWA and CAST/ELKS null terminals (605.08 ± 53.99pA for ΔGIWA n=11 and 539.99 ± 101.07pA DKO n=9; p=0.88 and 0.97 respectively, Figure 4C/E). Tail current magnitudes from ELKS ΔGIWA-GAP43 were similar to the values recorded in both the ELKS ΔGIWA group (927.06 ± 217.75pA ELKS ΔGIWA-GAP43, 804.71 ± 126.71pA ELKS ΔGIWA p=0.85) and the DKO condition (763.19 ± 114.26pA p=0.35). In addition, V_m_ showed no difference between ELKS ΔGIWA-GAP43 and FL ELKS (−27.89 ± 14.64mV ELKS ΔGIWA-GAP43 vs -45.15 ± 16.37mV FL ELKS p=0.30), nor ELKS ΔGIWA (−36.98 ± 31.60mV, p=0.78). There was a significant shift in the tail current V_0.5_. in ELKS ΔGIWA-GAP43 compared to FL ELKS (−13.45 ± 0.522mV ELKS ΔGIWA-GAP43 vs -20.66 ± 3.56mV FL ELKS, p=0.022)

**Figure 4.**
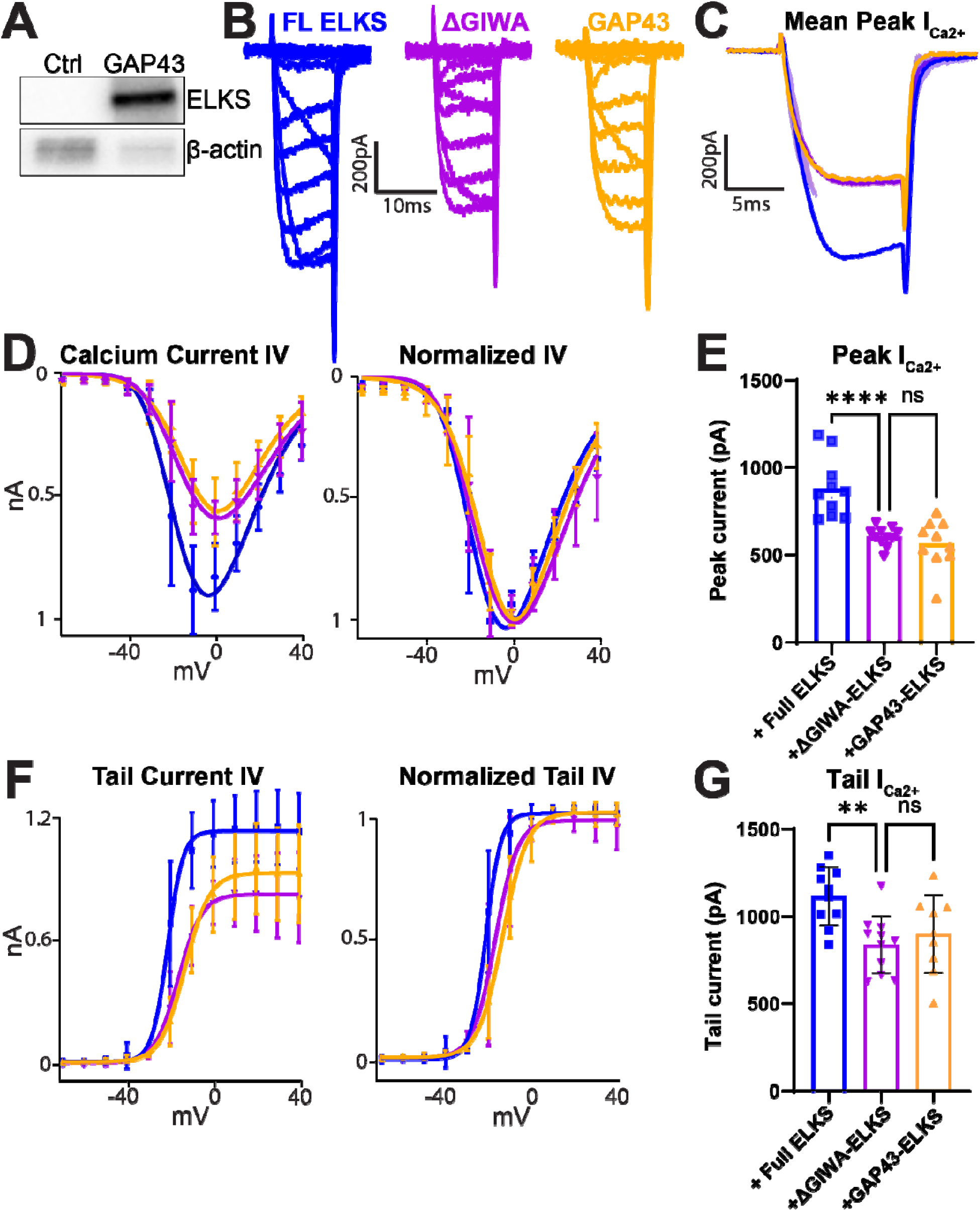
Targeting of ELKS to the presynaptic membrane fails to rescue I_Ca_. A Western blot showing ALFA antibody reactivity to chimeric ELKS ΔGIWA-GAP43 protein generated by HdAd compared to uninfected HEK293 cells. B. Representative series of whole-cell voltage-clamp I_Ca_ traces elicited by depolarizing steps from -70 to+40mV for FL ELKS (blue, n=10), ELKS ΔGIWA (purple n=11), and ELKS ΔGIWA-GAP43 (orange n=10) calyces. C. Average peak I_Ca_. D. IV relationship of Ca^2+^ currents in B, left, and normalized currents to the maximal Ca^2+^ current (I/I_Max_), right. E. Comparison of I_Ca_ as measured from start of the depolarization step to before the tail current. F. IV relationship of tail currents, left, and normalized to the maximal tail current (I_tail_/I_tail-MAX_), right. G. Bar graph comparison of tail Ca^2+^ current.

To evaluate the lack of rescue of presynaptic Ca_V_2 abundance with ELKS ΔGIWA-GAP43, we performed confocal analysis to determine ELKS ΔGIWA-GAP43 localization in the presynaptic terminal. Confocal imaging of ELKS ΔGIWA-GAP43 calyces revealed punctate localization (Figure 5A) in the AZ as the colocalization overlap between ELKS ΔGIWA-GAP43 and Bassoon was the same as the full-length rescue (M_2_ 0.36 ± 0.074 ELKS ΔGIWA-GAP43 n=50, vs 0.36 ± 0.074 FL ELKS n=48 p=1.00, Figure 5C). However, linear regression fits of the normalized fluorescence profiles across the AZs revealed a difference in the R^2^ of spatial covariance between ELKS ΔGIWA-GAP43 and Bassoon compared to FL ELKS (R^2^ 0.27 ± 0.22 ELKS ΔGIWA-GAP43 n=49 vs 0.47 ± 0.19 FL ELKS n=48 p<0.0001, Figure 5D) but was similar to ELKS ΔGIWA (0.26 ± 0.21 n=50 ELKS ΔGIWA p=0.99)

**Figure 5.**
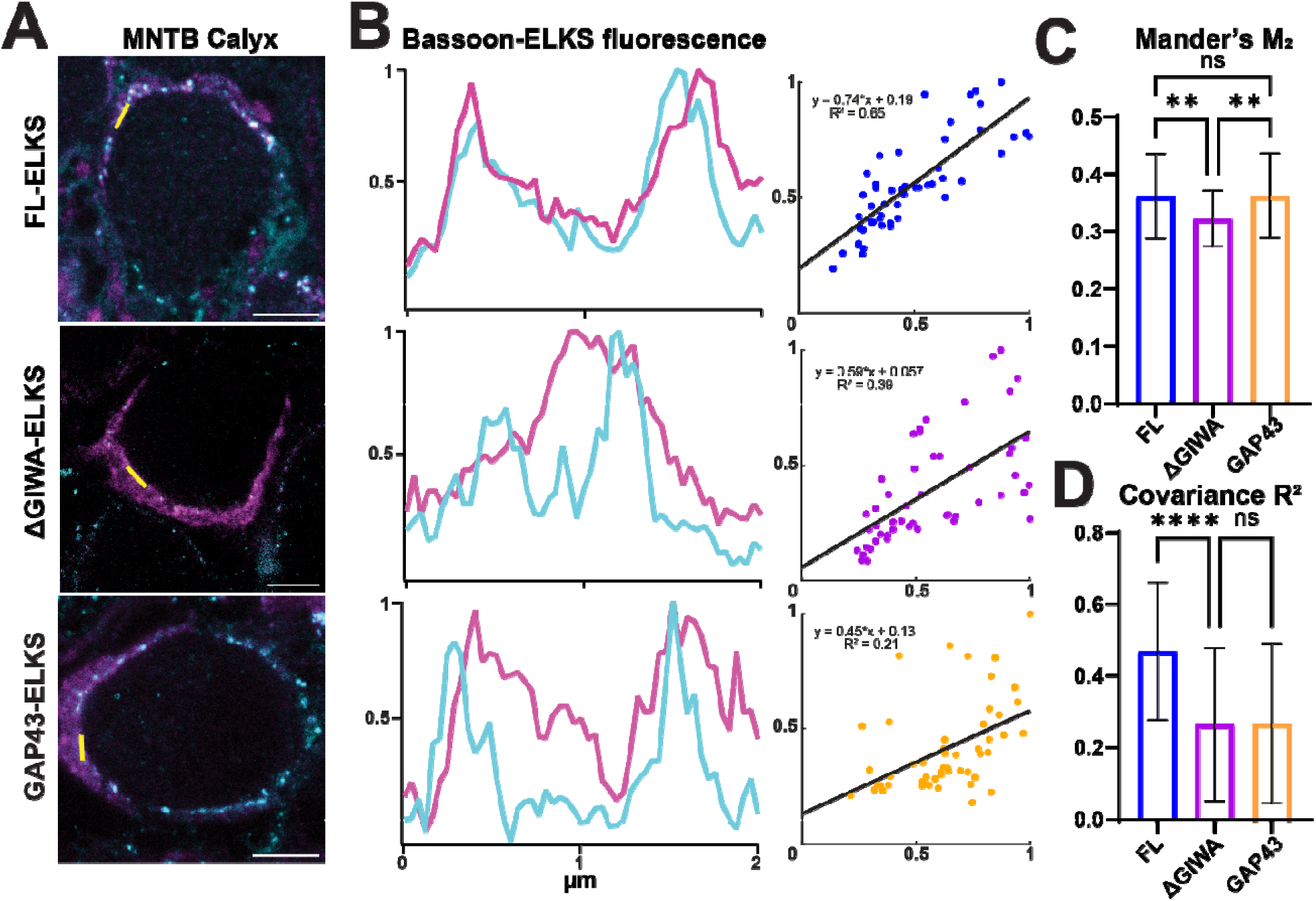
Presynaptic membrane targeting of ELKS fails to rescue ELKS localization to the presynaptic AZ. A. High-magnification confocal images of transduced calyces expressing either FL ELKS or ELKS ΔGIWA, or ELKS ΔGIWA-GAP43 with 2µm “line scan” drawn across 2 Bassoon-labeled AZs. B. Left. Example peak-normalized fluorescence intensity profiles for Bassoon (cyan) and ALFA-ELKS (magenta) along the 2µm line scans for FL ELKS (top) and ELKS ΔGIWA (bottom). Right. Linear regression scatter plots of (left) normalized Bassoon versus ALFA-ELKS fluorescence intensity across scanned active zones. C. Summary bar graphs of the Manders overlap coefficient between FL ELKS (n=48 calyces, 3 mice), ELKS ΔGIWA (n=50 calyces, 3 mice), and ELKS ΔGIWA-GAP43 (n=49 calyces, 3 mice). D. Spatial covariance as described by the goodness of fit (R^2^) of the linear regressions of FL ELKS and ELKS ΔGIWA, and ELKS ΔGIWA-GAP43.

Taken together, our findings demonstrate that the artificial membrane targeting of ELKS to the presynaptic terminal does not rescue presynaptic Ca_V_2 abundance and fails to restore proper ELKS localization in the AZ. Therefore, we conclude that the ELKS-RIM PDZ interaction is the key motif that regulates presynaptic Ca_V_2 levels and ELKS organization in the AZ.

### The ELKS N-terminal aa 161–200 coiled-coil motif is not required for Ca_V_2 abundance

The first coiled-coil domain of ELKS (aa 161–200) is an evolutionarily conserved 40-amino-acid region. Overexpression studies in PC12 cells demonstrated that this region regulates Ca^2+^-dependent exocytosis and ELKS colocalization with RIM2 (Inoue *et al*., 2006). Therefore, to test whether this conserved region regulated presynaptic Ca_V_2 channel abundance in neuronal synapses, we generated this N-terminal ELKS deletion (ELKS Δ161-200), Figure 6A). I-V analysis demonstrated no significant difference in the I_Ca_ current in ELKS Δ161-200 compared to FL ELKS (751.36 ± 49.37pA Δ161-200 n=10 vs 881.09 ± 172.83pA FL p=0.066, Figure 6C/E), The half-maximal activation voltage per gate V_m_ and showed no significant difference (−31.15 ±12.51mV Δ161-200 vs -45.15 ± 16.37mV p=0.59). However, we found a difference in the half-maximal tail current activation V_0.5_ (−9.85 ± 4.81mV ELKS Δ161-200 vs -20.66 ± 3.56mV FL ELKS p=0.0002, Figure 6F). These results show that 161-200 region is not required for regulation presynaptic Ca_V_2 abundance and may regulate Ca_V_2 biophysical properties (Table 3).

**Figure 6.**
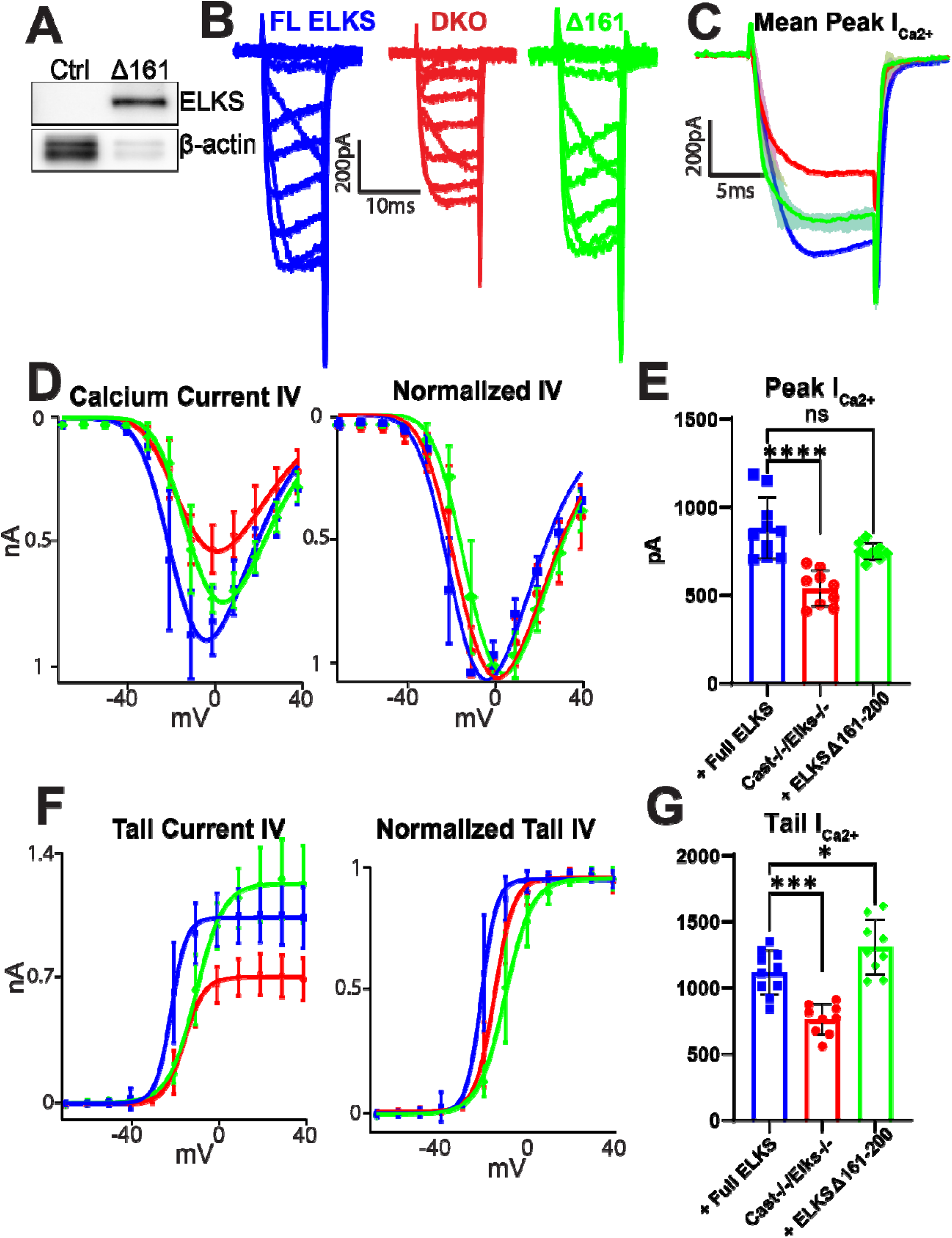
Conserved motif 161-200 of ELKS is not require for presynaptic CaV2 abundance. A. Western blot showing ALFA antibody reactivity to chimeric Δ161-200-ELKS protein generated by HdAd compared to uninfected HEK293 cells. B. Representative series of whole-cell voltage-clamp I_Ca_ traces elicited by depolarizing steps from -70 to+40mV for FL ELKS (blue, n=10), DKO (red n=9), and Δ161-200 (n=9) calyces. C. Average peak I_Ca_. D. IV relationship of I_Ca_ in B, left, and normalized currents to the maximal I_Ca_ (I/I_Max_), right. E. Comparison of I_Ca_ current as measured from start of the depolarization step to before the tail current. F. IV relationship of tail currents, left, and normalized to the maximal tail current (I_tail_/I_tail-max_), right. G. Bar graph summary comparison of tail Ca^2+^ current.

**Table 3.** ELKS Δ161-200 measurements of currents, voltage dependances, and capacitances.

| Parameter | Mean | SD | n | p | test |
|---|---|---|---|---|---|
| Peak Currents |  |  |  |  |  |
| Full-length ELKS | 881.1 | 172.8 | 10 | Control | One-way ANOVA |
| ELKS-Δ161-200 | 751.36 |  | 9 |  | Tukey’s post-hoc |
| CAST/ELKS -/- | 540.0 | 101.1 | 9 | <0.0001 |  |
| ICa km ELKS KO (mV) |  |  |  |  |  |
| Full-length ELKS | 14.36 | 3.43 | 10 | Control |  |
| ELKS-Δ161-200 | 15.33 | 3.05 | 9 | 0.14 |  |
| CAST/ELKS -/- | 21.92 | 11.67 | 9 | 0.95 |  |
| Tail Vhalf ELKS KO (mV) |  |  |  |  |  |
| Full-length ELKS | 20.66 | 3.56 | 10 | Control | One-way ANOVA |
| ELKS-Δ161-200 | 9.85 | 4.81 | 9 | <0.0001 | Tukey’s post-hoc |
| CAST/ELKS -/- | 15.00 | 3.15 | 9 | 0.011 |  |
| Membrane Capacitance (pF) |  |  |  |  |  |
| Full-length ELKS | 21.91 | 7.91 | 10 | Control | One-way ANOVA |
| ELKS-Δ161-200 | 13.98 | 2.83 | 9 | 0.0085 | Tukey’s post-hoc |
| CAST/ELKS -/- | 15.44 | 2.95 | 9 | 0.034 |  |

## Discussion

Elucidating the molecular mechanisms controlling presynaptic Ca_V_2 channel abundance is fundamental to understanding nervous system function in health and disease. In this study we demonstrated that the CAST/ELKS PDZ binding motif regulates presynaptic Ca_V_2 abundance and ELKS localization to the AZ. In addition, we found that the ELKS conserved coil-coil domain (161-200 aa) does not control presynaptic Ca_V_2 abundance. Therefore, we propose that the ELKS-RIM PDZ interaction is the key ELKS-RIM interaction that regulates presynaptic Ca_V_2 abundance and ELKS localization to the presynaptic AZ.

### The role of CAST/ELKS RIM-PDZ binding domain in regulation of presynaptic Ca_V_ channel abundance across species

Using ELKS ΔGIWA which removes ELKS ability to bind to RIM PDZ binding domain, we demonstrated that the PDZ binding motif is essential for ELKS role in regulating presynaptic Ca_V_2 abundance in mammals. There is significant evolutionary divergence between the mammalian and invertebrate CAST/ELKS family members (Deguchi-Tawarada *et al*., 2004; Wagh *et al*., 2006; Hida & Ohtsuka, 2010) which suggests that the potential CAST/ELKS mechanisms that regulate presynaptic Ca_V_ channel abundance and ELKS localization to the AZ are distinct between mammals and invertebrates. The *C. elegans* homolog, CeCAST, contains similar N-terminal coiled-coil domains and the C-terminus the GIWA motif which directly binds the PDZ domain of the RIM homolog UNC-10 (Deguchi-Tawarada *et al*., 2004; Hida & Ohtsuka, 2010). In contrast to mammalian studies on CAST/ELKS, loss of CeCast has no effect on presynaptic Ca_V_2 abundance, synaptic transmission, and AZ ultrastructure (Deken *et al*., 2005). Therefore, this implies that the *C. elegans* CAST-RIM-PDZ interaction is not essential for regulating presynaptic Ca_V_2 abundance.

*Bruchpilot* (BRP) is the *D. melanogaster* homolog of CAST/ELKS and is as an indispensable AZ protein. BRP mutants completely lack electron-dense T-bars, have defects in Ca_V_2 abundance, and show a significant reduction in evoked neurotransmitter release (Kittel *et al*., 2006; Wagh *et al*., 2006). Although the N-terminal coiled-coil domain of BRP shares significant sequence homology with ELKS/CAST its C-terminus is not well conserved and lacks the C-terminal RIM-binding GIWA sequence. Although *in vitro* studies have shown that BRP can bind Ca_V_2 directly (Fouquet *et al*., 2009), whether this interaction is necessary *in vivo* remains to be tested. Furthermore, currently there is no evidence that BRP directly interacts with RIM but rather indirectly via an interaction with Rim Binding Proteins (Petzoldt *et al*., 2020). Thus, this implies that the BRP molecular interactions that control presynaptic Ca_V_2 abundance and BRP localization are specific to Drosophila synapses.

### The ELKS PDZ interaction domain regulates presynaptic Ca_V_2 abundance and ELKS AZ localization

Although previous studies in mammals have demonstrated that ablation CAST/ELKS (Dong *et al*., 2018; Radulovic *et al*., 2020) or RIM1/2 (Han *et al*., 2011; Han *et al*., 2015) results in significant reduction in presynaptic Ca_V_2 abundance why they both lead to the same phenotype was unknown. Our findings provide a mechanistic link between ELKS and RIM as ELKS ΔGIWA and ELKS ΔGIWA-GAP43 failed to rescue presynaptic Ca_V_2 abundance. Although *in vitro* studies have shown that CAST/ELKS can bind the Ca_V_2 α_1_-subunit (Kiyonaka *et al*., 2012), based on our findings these interactions *in vivo* are not critical regulators of Ca_V_2 abundance. Therefore, we propose that the ELKS-RIM PDZ interaction creates a macromolecular complex that regulates presynaptic Ca_V_2 abundance and not a direct interaction between Ca_V_2 channels and RIM1/2 (Fig 7). Since CAST/ELKS and RIM both interact with Ca_V_β, we postulate that both CAST/ELKS and RIM bind to Ca_V_β in order to localize Ca_V_2 channel complexes to the presynaptic AZ. Our model is in contrast with previous models that proposed that a direct Ca_V_2.1 and 2.2 C-terminal RIM PDZ interaction controlled presynaptic Ca_V_2 abundance and organization. Prior studies demonstrated the ELKS-RIM PDZ interaction is a high affinity interaction of ∼270nM, while the Ca_V_2 C-terminal-RIM PDZ interaction is 100-fold weaker ∼20µM (Lu *et al*., 2005). Based on the strength of these interactions it is likely that RIM and ELKS are tightly bound *in vivo* and limits the ability of the Ca_V_2 C-terminus to bind the RIM PDZ domain *in vivo*. Furthermore, multiple studies using natural splice variants or deletion mutations have demonstrated that loss of Ca_V_2 PDZ binding domain does not alter presynaptic Ca_V_2 abundance (Cao *et al*., 2004; Hirano *et al*., 2017; Lubbert *et al*., 2017; Heck *et al*., 2019; Li *et al*., 2024). Taken together, these data indicate that the RIM-Ca_V_2 PDZ interaction is not essential for regulating presynaptic Ca_V_2 abundance.

**Figure 7.**
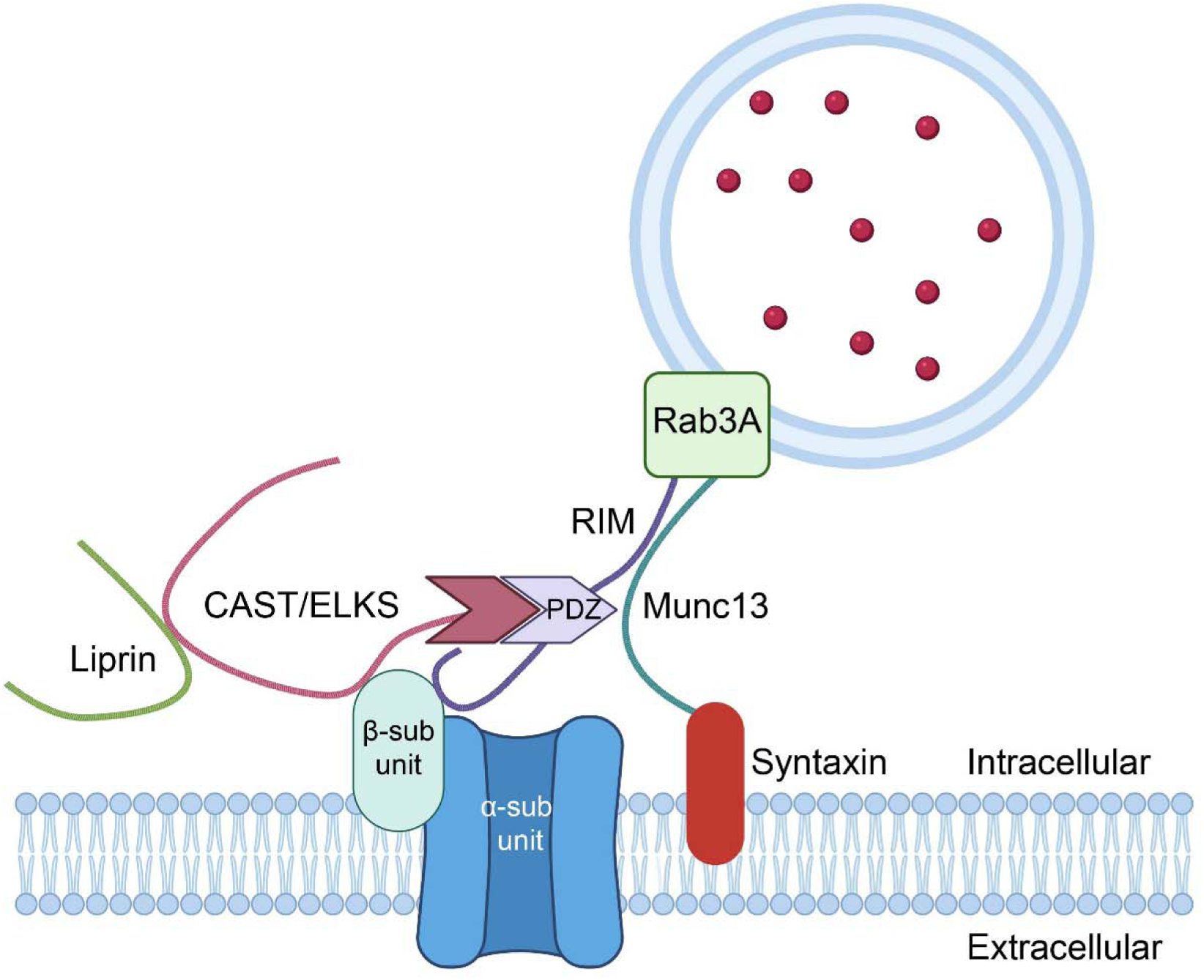
Proposed model of CAST/ELKS with RIM for maintaining Cav2 abundance. Cartoon representation of proposed interaction of CAST/ELKS and RIM at the active zone. In this model the Cavβ4 subunit serves as a key scaffold molecule for binding both CAST/ELKS and RIM. This highlights the key interaction of RIM and CAST/ELKS at the PDZ domain.

Biochemical studies have demonstrated that CAST/ELKS binds to RIM independent of the PDZ interaction (Takao-Rikitsu *et al*., 2004; Deken *et al*., 2005). Furthermore, recent studies have shown that many AZ proteins including CAST and ELKS may exist in liquid-liquid Phase condensates (LLPCs) (McDonald *et al*., 2020; Liang *et al*., 2021; Jin *et al*., 2025). Therefore, it has been hypothesized that LLPCs may play an important role in AZ organization and presynaptic Ca_V_ abundance. Our findings showed that replacement of the PDZ binding motif with the GAP43 plasma membrane targeting motif failed to rescue either presynaptic Ca_V_2 abundance or ELKS localization in the AZ. However, we did find some differences between ELKS ΔGIWA-GAP43 and ELKS ΔGIWA, where ELKS ΔGIWA-GAP43 localized to the AZ but with altered distribution while ELKS ΔGIWA failed to localize to the AZ. These findings demonstrate that the ELKS/RIM PDZ interaction does not just target to the presynaptic AZ, and furthermore that simple targeting of ELKS to the presynaptic AZ does not fully restore ELKS functions. Our findings imply that the ELKS-RIM PDZ interaction may have multiple functions: 1) stabilization of ELKS and RIM within an LLPC to independently promote presynaptic Ca_V_2 channel localization, 2) ELKS targeting to the AZ, and 3) stabilization of ELKS within the AZ. However, future experiments will need to test this. Regardless, since both ELKS ΔGIWA and ELKS ΔGIWA-GAP43 fail to rescue presynaptic Ca_V_2 abundance, this suggests that other non-PDZ RIM interactions are insufficient for in trafficking ELKS to the presynaptic terminal. This is supported by studies that have shown that hippocampal cultures, significant truncation of the C-terminal portion of ELKS including the GIWA sequence did not impact hypertonic release, however this is not Ca^2+^ channel dependent(Held *et al*., 2016).

### Limitations of our study

While we clearly demonstrated that the ELKS/RIM PDZ interaction is essential for regulating presynaptic Ca_V_2 abundance, there are limitations to our study. Our ELKS localization measurements utilized bassoon as the presynaptic AZ marker, and we only performed confocal microscopy analysis which has resolution limitations. Therefore, to better localize the mutant ELKS proteins relative to other AZ proteins such as Munc13 or RIM SDS-FFRIL, super resolution, or expansion microscopy would be needed. In addition, we did not look at trafficking to determine if CAST/ELKS, RIM, and Ca_V_2.1 channels are found in the same trafficking complexes. Future studies will be needed to resolve this question. Finally, we did not analyze how these mutants impact AP-evoked release. However, since the reduction in presynaptic Ca_V_2 abundance with the loss of the ELKS-RIM PDZ interaction was similar to that of CAST/ELKS DKO, it is likely that this will impact synaptic transmission in a similar manner.

## Additional Information

## Acknowledgements

This work was supported by the National Institutes of Deafness and Other Communication Disorders (R01 DC014093), the National Institute of Neurological Disorders and Stroke (R01 NS110742). We thank Young lab members for feedback their critiques of the manuscript.

## Author contributions

B.J.S, M.B. J.Z. performed experiments and analyzed data.. S.M.Y, Jr planned the project and analyzed data. B.J.S. and S.M.Y, Jr. wrote the manuscript. All authors jointly revised the paper, approved the final version of the manuscript, agree to be accountable for all aspects of the work in ensuring that questions related to the accuracy or integrity of any part of the work are appropriately investigated and resolved, all persons designated as authors qualify for authorship, and all those who qualify for authorship are listed.

